# Testing causes prediction errors that expand hippocampal representations

**DOI:** 10.64898/2026.12.02.770731

**Authors:** Haopeng Chen, Janne Reynders, Cristian Buc Calderon, Tom Verguts

## Abstract

Why is testing more effective than studying for learning and memory^1^? Growing evidence suggests that learning during testing (rather than studying) is driven by prediction errors (the mismatch between expected and actual feedback), which engage dopaminergic systems to support efficient learning^2–4^. However, real-world learning typically lacks explicit feedback, yet testing advantages occur also in the absence of feedback^1,5–7^. We propose that learners compute temporal prediction errors (mismatches between successive predictions) during feedback-free testing, which are attenuated during studying because correct answers are immediately provided. We provide converging computational, behavioural, and neural evidence for this account. A neural network that learns from temporal prediction errors reproduces several findings on the feedback-free testing effect and generates two unique and novel predictions. First, and behaviorally, the feedback-free testing effect should be maximal at intermediate levels of prior knowledge, where temporal prediction errors are largest. Second, and neurally, testing should elicit canonical dopaminergic regions, which expand hippocampal memory representations, thus reducing interference to ensure long-term retention. Our behavioural and fMRI experiments validate both model-derived predictions. Together, these findings establish temporal prediction error as a unifying framework for the testing effect, and more broadly for self-supervised learning in both human and artificial learning.

## Main

What helps you remember the material for tomorrow’s chemistry examination better, re-reading your book (studying) or engaging in question-and-answer practice (testing)? Most people think the first, but research shows very robustly that the second method yields better results. Since the first empirical demonstration that testing enhances memory more than studying in 1909^8^, the testing effect has been observed both with feedback^9–11^ and without feedback^1,5–7,12^, and across widespread domains, including foreign vocabulary^1^, prose passages^5^, and classroom materials^13^. However, despite its obvious practical relevance, why testing is more effective than studying has also puzzled researchers and educators for more than 100 years. To solve this puzzle, we develop a temporal prediction error framework, showing how temporal prediction errors generated during testing, rather than studying, expand hippocampal representations and thereby reduce interference and forgetting.

Learning from prediction errors is crucial across artificial intelligence^14,15^ and human cognition^16–18^, where the primary goal is to minimize prediction errors. Prediction errors typically manifest as the discrepancy between predictions and feedback^16^. In earlier work, we established that such prediction errors and their underlying dopaminergic circuitry (i.e., ventral striatum and midbrain) could explain the feedback-based testing effect^2,19^. However, learning does not only integrate external knowledge but also emerges in a more common and natural type of context, namely, without feedback, suggesting a form of self-supervised learning^20–22^. Indeed, the testing effect persists even if the external feedback is absent^1,5–7^.

Interestingly, extensive evidence suggests that a sense of correctness^23,24^, or confidence^25–27^, can serve as an internal feedback signal that supports self-supervised learning. Moreover, prediction errors can also arise from inconsistencies between successive predictions over time^4,15,17,28–30^. For example, when answering the riddle “What goes up, but never comes down?”, people may initially have no idea or several plausible predictions (e.g., smoke, staircase, helium balloons…), but then suddenly realize that the answer is “age.” The discrepancy between earlier predictions and the eventual correct prediction elicits a large temporal prediction error to promote new learning. As a result, little or no new learning is expected when the temporal prediction error is minimal. Moreover, only during feedback-free testing (as opposed to studying), people must retrieve the correct answer on their own, which provides a chance to start with an ambiguous prediction but eventually arrive at the correct answer. Although there is extensive modeling^4,15^ and cognitive neuroscience evidence^17,24–29,31^ for learning from temporal prediction errors, it remains unclear whether temporal prediction error (TPE) can explain the feedback-free testing effect, and thus support self-supervised learning.

Here, we combined computational modeling, behavioural, and fMRI experiments to address this issue. Our TPE-based model reproduces several critical features of the testing effect and generates two unique predictions. Behaviorally, the testing effect should be strongest when the learner’s prior knowledge is at an intermediate level, where TPE is most likely to occur. Indeed, weak prior knowledge consistently leaves learners unable to generate a prediction, whereas strong prior knowledge yields consistently confident predictions throughout testing. Neurally, testing-induced TPE should promote hippocampal representational expansion (i.e., dissimilar hippocampal representations of different memories), thereby reducing memory interference to facilitate subsequent retrieval. Behavioural and fMRI experiments confirm both model-based predictions. Together, these findings support a TPE account of the feedback-free testing effect and provide a principled way to design and interpret testing-relevant empirical paradigms.

## Temporal prediction error model

### Model architecture

We implement an associative neural network whose task is to learn mappings between two arbitrary stimulus sets (Fig. 1a-b); we use second-language (L2) to first-language (L1) translation for illustration. The input layer encodes L2 words, whereas the output layer encodes L1 translations. Connections from the L2 input layer to the L1 output layer encode associations between L2 and L1 words, which are updated over the course of learning. Moreover, a teacher layer can directly map the correct L1 translation onto the L1 output layer (i.e., the teacher-output connections are fixed), providing ground-truth translation.

**Fig. 1.**
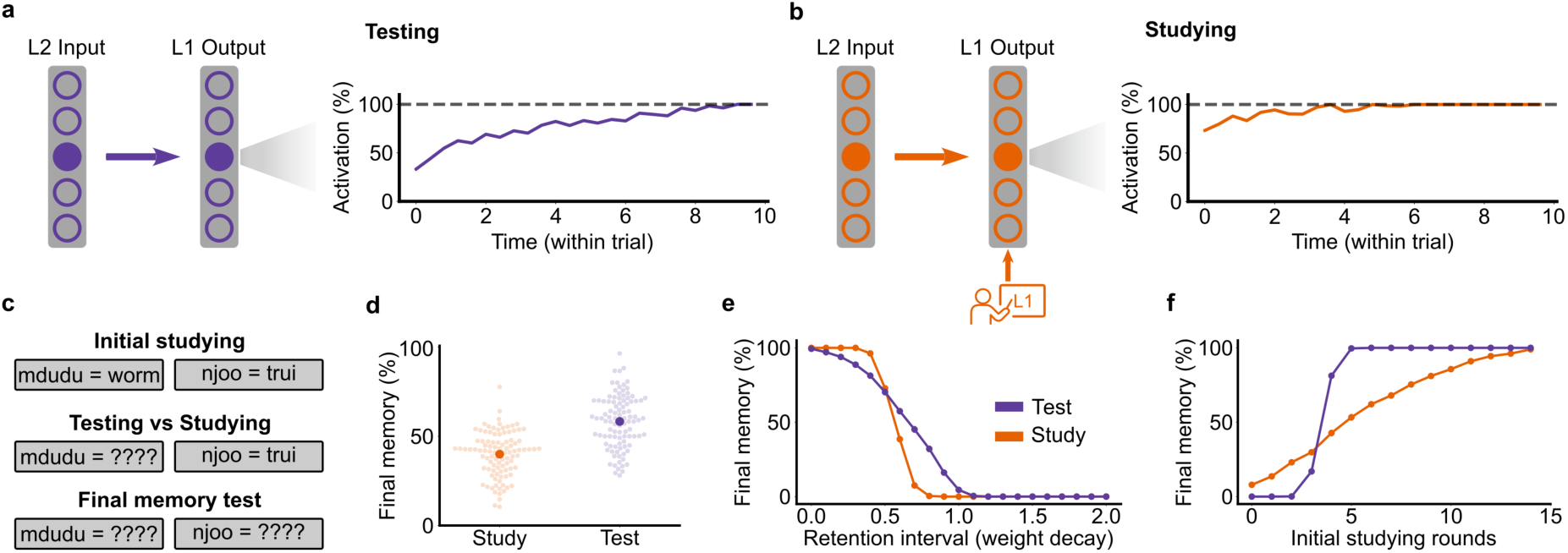
TPE model reproduces the testing effect. **a-b,** The TPE model comprises an L2 input layer and an L1 output layer. In the testing condition (Panel a), the TPE model generates an L1 translation from an L2 input, with output activation evolving according to a drift-diffusion-like process. In the studying condition (Panel b), a teacher layer supplies the correct L1 translation to the output layer, facilitating accurate retrieval. L2-L1 connections are updated by minimizing temporal prediction errors, defined as the difference between initial and final output activations. **c,** The TPE model is trained on a standard testing effect paradigm. The model first undergoes initial studying of L2-L1 word pairs, followed by either a testing or studying phase, and a final test. **d-e,** The TPE model reproduces the testing effect and the increasing testing effect with forgetting. **f,** The TPE-elicited testing effect peaks at intermediate levels of initial studying. Final memory (y-axis) was measured by the final activation of the correct output neuron on each trial. All results are from 100 simulations.

On each trial, the L1 output layer receives either the L2 input alone (Test; Fig. 1a) or both the L2 input and the teacher feedback (Study; Fig. 1b). L1 output activation accumulates toward a threshold in a manner analogous to drift-diffusion processes^32^. Both the initial activation and the rate of accumulation are governed by input strength and stochastic noise: stronger L2-L1 connections, or the extra teacher feedback, produce higher initial activation and faster accumulation. Because stochastic noise attenuates activation, the L1 output neuron’s activation increases only when the input signal is sufficiently strong to overcome noise. Otherwise, the output neuron’s activation remains near zero. Learning (i.e., the updating of L2-L1 connections) is driven by the difference between initial and final activations of output neurons (final – initial activation), defined as TPE (see model details in Methods).

### Experimental design

We employ the TPE model to implement a typical testing effect paradigm (Fig. 1c). The model first completes four rounds of initial studying on twenty L2-L1 word pairs (Extended Data Fig. 1a), thereby acquiring prior knowledge for the subsequent task. Then, the TPE model undergoes either a testing or studying manipulation (Phase 2), followed by a final test (Phase 3). A retention interval is introduced between Phase 2 and Phase 3 (implemented via weight decay of the L2-L1 connections).

### Testing effect

In the testing condition, the model receives only the L2 input and generates the L1 translation based on initial studying (Fig. 1a). Consequently, temporal prediction errors depend entirely on L2-L1 connections. When the L2-L1 knowledge is at an intermediate level, output activation overcomes stochastic noise over time and evolves from a moderate initial activation to the threshold, producing a large temporal prediction error (Extended Data Fig. 1b; Upper panel). By contrast, excessively strong or weak initial studying keeps the output activation at ceiling or floor levels, respectively, yielding small temporal prediction errors. In the studying condition (Fig. 1b), teacher feedback is shown together with the L2 input. The model still attempts to retrieve the L1 translation during studying, but teacher feedback increases initial output activation (see Methods), thereby reducing, but not eliminating, TPE and the resulting weight updates (Extended Data Fig. 1b; Lower panel). Due to TPE, L2 knowledge after testing, compared to studying, is more robust (Extended Data Fig. 1c), leading to a testing effect on final memory (Fig. 1d).

### Increased testing effect with retention interval

The TPE model also captures the well-established finding that the testing effect increases with retention interval (Fig. 1e)^1,5,33^. This is because testing produces a broad distribution of temporal prediction errors across word pairs, with large temporal prediction errors following successful retrieval, whereas small temporal prediction errors follow unsuccessful retrieval (Extended Data Fig. 2a). In contrast, studying consistently produces intermediate temporal prediction errors. The distribution of correct L2-L1 connections reflects this distribution of TPEs (Extended Data Fig. 2b). As a result, after a brief retention interval, weak connections formed during testing fall below the stochastic noise level, whereas most connections formed during studying remain above the noise, producing a studying advantage (Extended Data Fig. 2c). However, after a more extensive retention interval, only strong connections formed during testing remain above the noise level, producing a testing advantage (Extended Data Fig. 2d). These findings are consistent with the bifurcation theory of the testing effect^34,35^: The TPE model provides a mechanistic implementation of this theory. Interestingly, previous studies found that studying sometimes outperforms testing on an immediate final memory test^5^, whereas in other cases it produces immediate memory comparable to that produced by testing^36^. Our TPE model reconciles these seemingly conflicting findings by showing that the strength of initial studying modulates the interaction between learning modality (testing / studying) and retention interval (details in Extended Data Fig. 2e-h).

### Testing effect peaks at moderate initial studying

We next manipulate the number of initial studying rounds, which reveals a clear interaction between initial studying rounds and the testing effect (Fig. 1f). When initial studying is weak, the model fails to retrieve the correct L1 translation in the testing condition, resulting in weak temporal prediction errors. Instead, the teacher feedback in the studying condition promotes successful retrieval and produces larger temporal prediction errors (Extended Data Fig. 3a). At an intermediate level of initial learning, the model successfully retrieves the correct L1 translation in the testing condition and generates strong temporal prediction errors (Extended Data Fig. 3b). In contrast, temporal prediction error remains low in the studying condition due to the teacher feedback. When initial learning is too strong, strong L2-L1 connections lead to small temporal prediction errors in both testing and studying, eliminating the testing advantage (Extended Data Fig. 3c).

### Neural TPE model

Finally, we extend the TPE model by adding a hippocampal hidden layer, yielding a neural TPE (NTPE) model to explore the potential neural mechanism underlying the testing effect. The NTPE model replicated the same behavioral findings as the TPE model. To store information reliably, it expanded its hippocampal representations (i.e., more differentiated hippocampal patterns for different L2 words), thereby reducing interference to support more reliable memory retrieval. This NTPE-derived neural assumption is consistent with established evidence that prediction errors engage dopaminergic systems to refine hippocampal representations^37–42^. The NTPE model is described in detail in the Methods and Extended Data Fig. 4.

### Behavioural validation of the TPE account Behavioural experiments

Our behavioural experiments tested whether human participants exhibited the interaction between initial studying (weak / strong) and learning modality (studying / testing) predicted by the TPE model (Fig. 2a-c; see detailed experimental procedure in Methods). We recruited 144 native Dutch speakers. In Phase 1, participants studied 40 Swahili-Dutch word pairs to acquire prior knowledge, with 71 participants completing two study rounds and another 73 completing five (Fig. 2a). In Phase 2, participants completed both testing and studying trials (within-subject; 20 items for each condition; Fig. 2b). During testing trials, participants had 8 seconds to retrieve the Dutch translation in mind and pressed the space bar to indicate successful retrieval. Retrieval accuracy was verified by requiring participants to report a randomly probed letter of the Dutch translation (i.e., selecting from 9 options using the mouse). In studying trials, the correct Dutch translation was shown together with the Swahili word; all other procedures were the same as those of testing trials. Participants provided a confidence rating in their retrieved word at the end of each trial. The final test (Phase 3), conducted 24 hours later, used the same procedure as testing trials in Phase 2 (Fig. 2c).

**Fig. 2.**
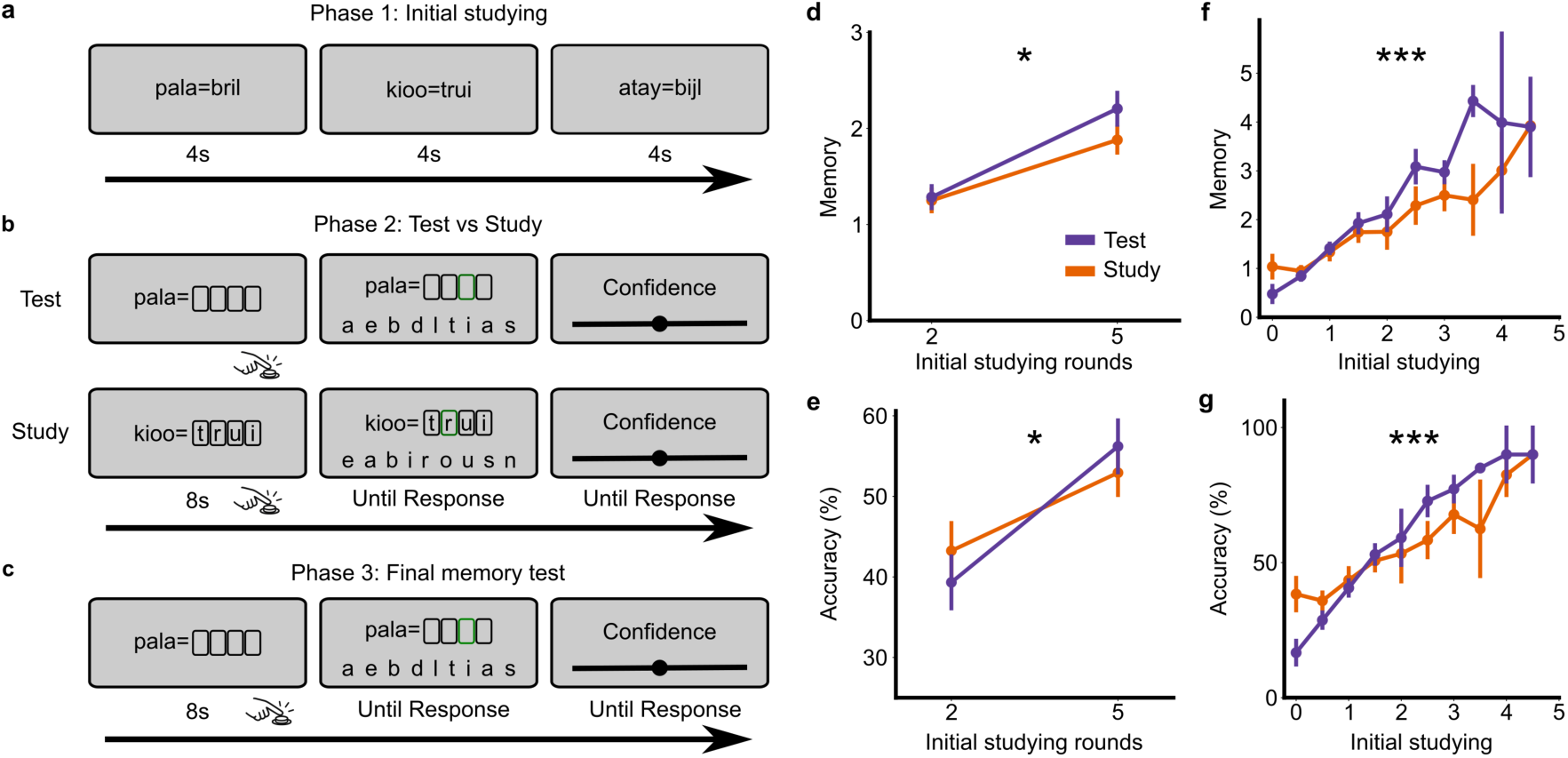
Intermediate initial studying promotes the strongest human testing effect. **a-c,** In behavioural experiments, participants first completed initial studying on 40 Swahili-Dutch word pairs (2 rounds in Experiment 1; 5 rounds in Experiment 2; Panel a), followed by test or study in Phase 2 (Panel b), and a final memory test 24 hours later (Phase 3; Panel c). **d-e,** At the group level, a significant interaction between initial studying rounds and learning modality was observed. The testing effect was not significant with 2 initial studying rounds but was significant with 5 initial studying rounds. **f-g,** At the individual level, the interaction between initial studying and learning modality was also significant, with the largest testing effects at intermediate initial studying levels. **Note:** *p* > .05^n.s^.; *p* < .05*; *p* < .01**; *p* < .001***. All asterisks indicate interactions.

### Testing effect peaks at intermediate initial studying

We retained only participants whose final testing accuracy was significantly above chance level (results remained robust when all participants were included; Extended Data Fig. 5). The final sample comprised 95 participants, of whom 37 completed two initial learning rounds and 58 completed five. Final testing performance (termed “memory”) was quantified using a composite measure combining accuracy and reaction time (accuracy / reaction time), approximating drift rate in a drift-diffusion model (results remained robust when final testing accuracy was used; see below). Behavioral results showed a significant interaction between initial studying and learning modality (Fig. 2d; *χ*^2^(1, N = 95) = 5.167, *p* = .023, *β* ± *95% CI* = .034 ± .029), with the significant testing effect emerging only in the five-round initial studying condition (five rounds: *χ*^2^(1, N = 58) = 14.876, *p* < .001, *β* ± *95% CI* = .071 ± .036; two rounds: *χ*^2^(1, N = 37) = .145, *p* = .703, *β* ± *95% CI* = .009 ± .048). To characterize the interaction effect more precisely, we further estimated each participant’s mean testing performance in Phase 2 (only testing trials) as an individual-level measure of initial studying, which also yielded a significant interaction effect between the initial studying and learning modality (Fig. 2f; *χ*^2^(1, N = 95) = 24.786, *p* < .001, *β* ± *95% CI* = .076 ± .030). Critically, the testing effect peaked at intermediate levels of initial studying, consistent with the TPE prediction. Moreover, when final testing accuracy was used as the dependent variable, the interaction effect between initial studying and the testing effect was still significant at both group level (*χ*^2^(1, N = 95) = 5.551, *p* = .018, *b* ± *95% CI* = .085 ± .071, Fig. 2e) and individual level (*χ*^2^(1, N = 95) = 26.994, *p* < .001, *β* ± *95% CI* = .202 ± .076, Fig. 2g). At the individual level, the testing effect was again the strongest at intermediate levels of initial studying (Fig. 2g).

### Neural validation of the TPE account fMRI experiment

Our fMRI experiment investigated whether the testing effect is supported by dopamine-enhanced hippocampal representational expansion, as predicted by the NTPE model. The fMRI experiment closely followed the design of our behavioural experiments but differed in two important respects (Fig. 3). First, all participants completed five rounds of initial studying to ensure the testing effect was significant (i.e., based on our behavioural experiments). Second, after test or study (Phase 2), a randomly selected subset of Swahili words (20/40) was presented in Phase 3 to estimate word-specific neural representations and assess representational expansion (Phase 3; Fig. 3c). The remaining 20 Swahili words served as controls for the potential effects of representational measurement on the final test. Phase 3 comprised four runs, with each word presented twice per run in random order.

**Fig. 3.**
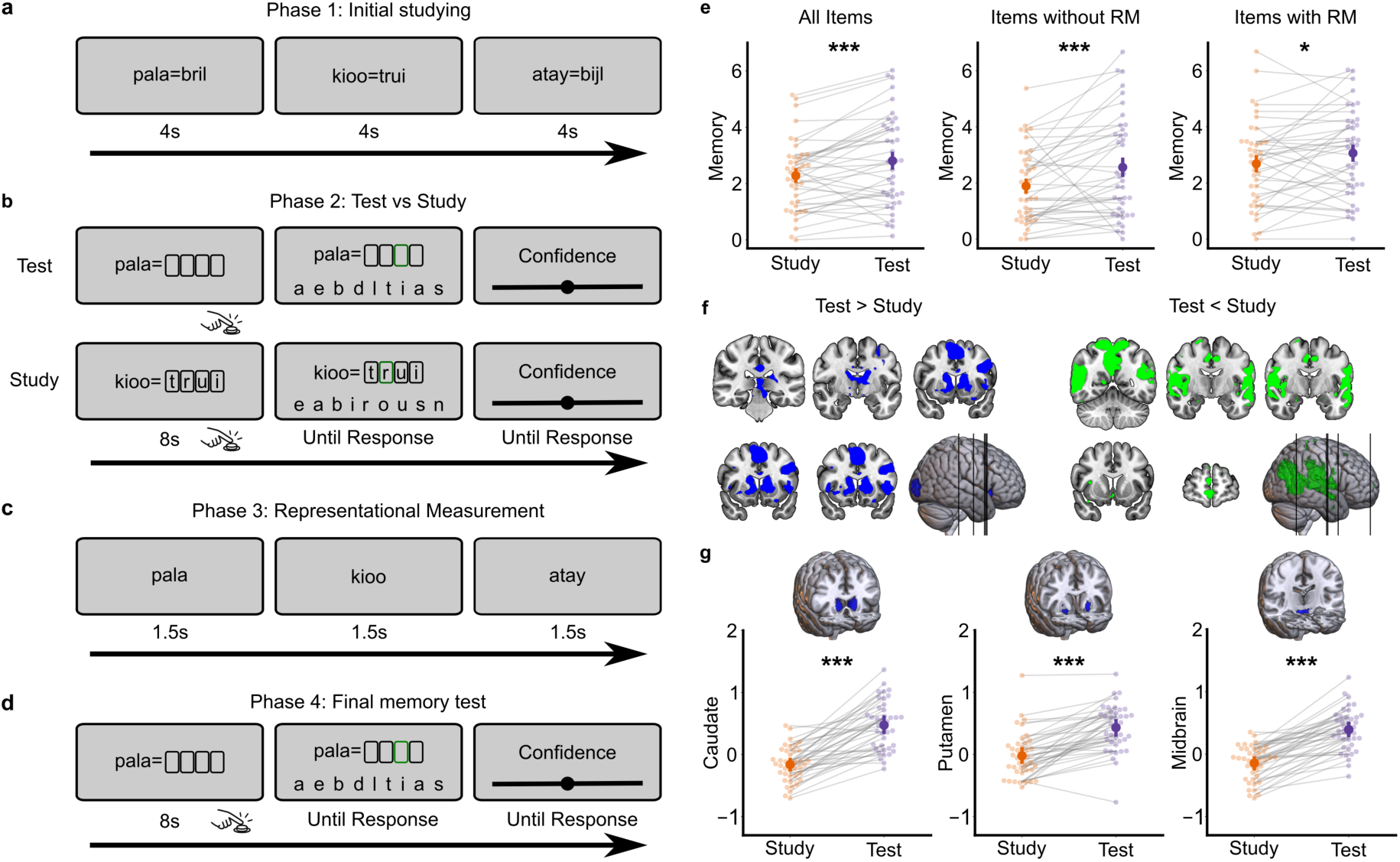
Testing effect on neural activations. **a-d,** In the fMRI experiment, participants completed five rounds of initial studying on 40 Swahili-Dutch word pairs (Panel a), followed by test or study in Phase 2 (Panel b), neural representational measurement of a random subset of Swahili words (20/40; each word was presented eight times in random order) in Phase 3 (Panel c), and in a final memory test 24 hours later (Phase 4; Panel d). Only Phases 2 and 3 were in the scanner. **e,** The testing effect was significant when all word pairs were included (left panel) and for word pairs without representational measurement (middle panel) and for word pairs with representational measurement (right panel). RM: Representational Measurement. **f-g,** Testing, relative to studying, elicited greater activation in the dorsal (caudate) and ventral (putamen) striatum and midbrain. **Note:** *p* > .05^n.s.^; *p* < .05*; *p* < .01**; *p* < .001***.

### Testing engages canonical dopaminergic regions

Behavioral results replicated the feedback-free testing effect on final memory (Fig. 3e, left panel; *χ*^2^(1, N = 40) = 19.040, *p* < .001, *β* ± *95% CI* = .095 ± .042) and final accuracy (Extended Data Fig. 6). Moreover, the interaction between learning modality (testing / studying) and representational measurement (with / without) was not significant, which means that representational measurement did not significantly change the magnitude of the testing effect. Indeed, testing effects were both significant for items without representational measurement (Fig. 3e, middle panel; *χ*²(1, *N* = 40) = 15.774, *p* < .001, *β ± 95% CI* = .122 ± .060) and for items with representational measurement (Fig. 3e, right panel; *χ*²(1, *N* = 40) = 5.121, *p* = .024, *β ± 95% CI* = .070 ± .061). Importantly, fMRI results showed greater activation in the dorsal (i.e., caudate; *χ*^2^(1, N = 40) = 112.730, *p* < .001, *β* ± *95% CI* = .687 ± .131) and ventral striatum (i.e., putamen; *χ*^2^(1, N = 40) = 63.419, *p* < .001, *β* ± *95% CI* = .525 ± .133) and midbrain (*χ*^2^(1, N = 40) = 121.900, *p* < .001, *β* ± *95% CI* = .666 ± .122) during testing than during studying (Fig. 3f-g).

### Testing leads to hippocampal representational expansion

To examine representational expansion, we extracted the neural representation (i.e., voxel-wise activation patterns) of each Swahili word in the hippocampus (Fig. 4a-b). We then computed pairwise hippocampal representational dissimilarity among all Swahili words to construct a representational dissimilarity matrix for each participant (Fig. 4c). Finally, we calculated the mean representational dissimilarity separately among tested and studied Swahili words (Fig. 4d). We repeated the above analysis across all regions defined by the Harvard-Oxford atlas.

**Fig. 4.**
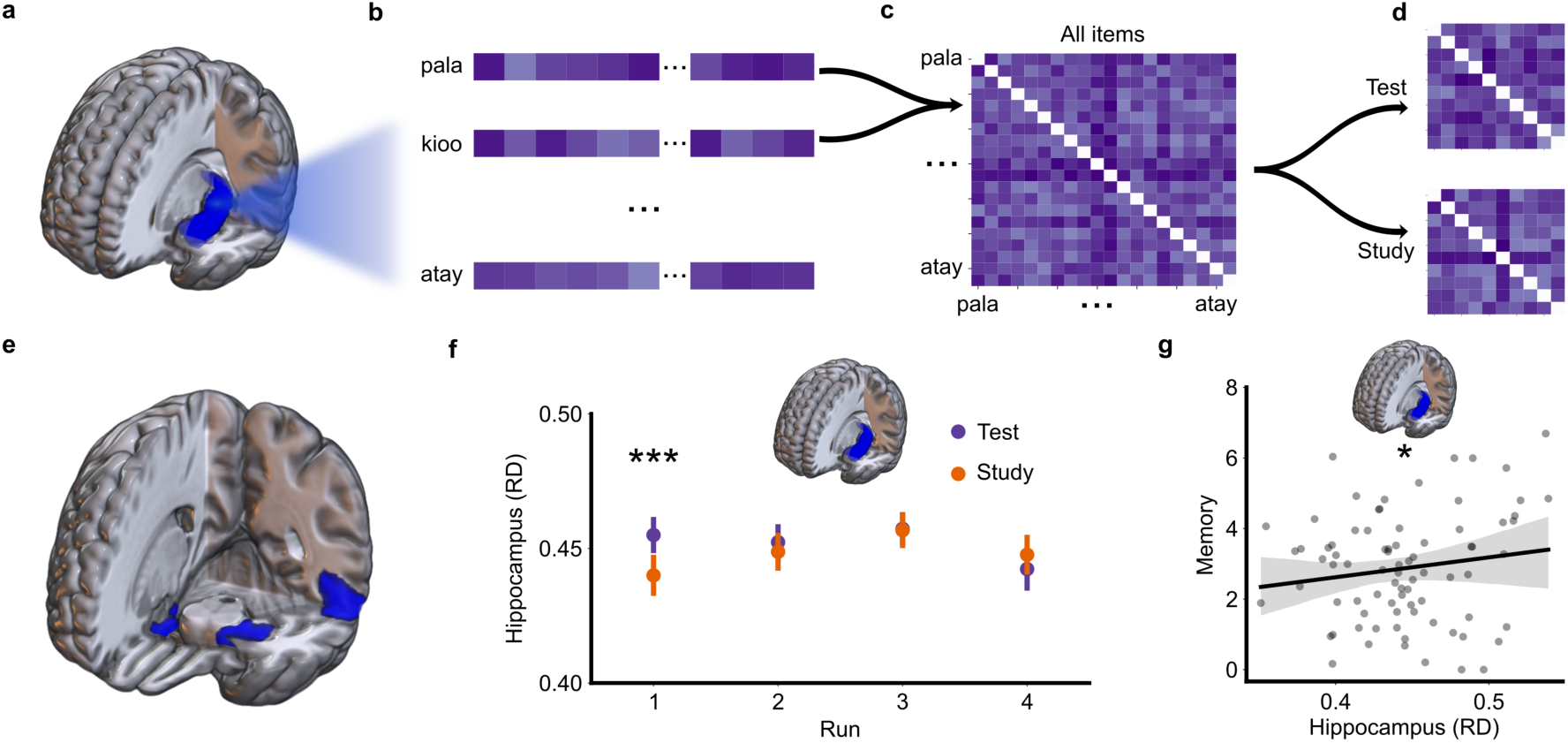
Testing effect on hippocampal representational expansion. **a-d,** An illustration of the representational dissimilarity analysis. Voxel-wise neural representations of each Swahili word were extracted within a region of interest (e.g., hippocampus; Panels a-b). Then, pairwise neural representational dissimilarities across all Swahili words were computed to generate a representational dissimilarity matrix (Panel c), from which mean representational dissimilarities were calculated separately for tested and studied Swahili words (Panel d). This procedure was applied across all regions in the Harvard-Oxford atlas. **e,** The hippocampus, parahippocampal cortex, and inferior temporal cortex exhibited greater representational dissimilarity for tested than studied Swahili words. **f,** In Run 1 of representational measurement (Phase 3), the hippocampus showed greater representational dissimilarity following testing than studying. With repeated exposure, hippocampal representations became uniformly dissimilar across all Swahili words regardless of condition. RD: Representational dissimilarity. **g,** The neural representational dissimilarity of the hippocampus positively predicted the final memory. **Note:** *p* > .05^n.s.^; *p* < .05*; *p* < .01**; *p* < .001***.

During the first representational measurement run of Phase 3, the hippocampus, parahippocampal cortex, and inferior temporal cortex exhibited greater representational dissimilarity for tested than for studied Swahili words (Fig. 4e; after Bonferroni correction). Notably, the interaction between learning modality (testing / studying) and run (1 -4) was significant across the hippocampus, parahippocampal cortex, and inferior temporal cortex (*F*(3, 117) = 4.917, *p* = .003, *η_p_*^2^ = .112). To be specific, after the first run, representational dissimilarity reached comparable levels for tested and studied Swahili words in the hippocampus (Fig. 4f; Run 1: *χ*^2^(1, N = 40) = 16.266, *p* < .001, *β* ± *95% CI* = .190 ± .095; Run 2: *χ*^2^(1, N = 40) = .716, *p* = .403, *β* ± *95% CI* = .048 ± .115; Run 3: *χ*^2^(1, N = 40) = .010, *p* = .921, *β* ± *95% CI* = .008 ± .156; Run 4: *χ*^2^(1, N = 40) = 1.636, *p* = .208, *β* ± *95% CI* = -.063 ± .100), parahippocampal cortex (Extended Data Fig. 7a-b), and inferior temporal cortex (Extended Data Fig. 7c). This interaction suggests that presenting a Swahili word alone automatically elicits retrieval of its Dutch translation, thereby promoting representational expansion. Moreover, representational expansion at the end of learning (i.e., in Run 4) in the hippocampus (Fig. 4g) and parahippocampal cortex (Extended Data Fig. 7d-e) positively predicted final memory (Hippocampus: *χ*^2^(1, N = 40) = 5.087, *p* = .027, *β* ± *95% CI* = .271 ± .239; Left parahippocampal cortex: *χ*^2^(1, N = 40) = 6.112, *p* = .016, *β* ± *95% CI* = .314 ± .254; Right parahippocampal cortex: *χ*^2^(1, N = 40) = 6.402, *p* = .011, *β* ± *95% CI* = .413 ± .247). In contrast, representational dissimilarity in the inferior temporal cortex (i.e., Run 4) was not associated with final memory (*χ*^2^(1, N = 40) = .016, *p* = .899, *β* ± *95% CI* = -.015 ± .240; Extended Data Fig. 7f).

### Caudate-Hippocampus path mediates testing effect

Finally, we constructed a mediation model with learning modality (testing / studying) as the predictor, caudate activation and hippocampal representational dissimilarity as neural mediators, and final assessment memory as the outcome (Fig. 5). Caudate activation, hippocampal representational dissimilarity, and final memory were averaged separately for testing and studying conditions within each participant.

**Fig. 5.**
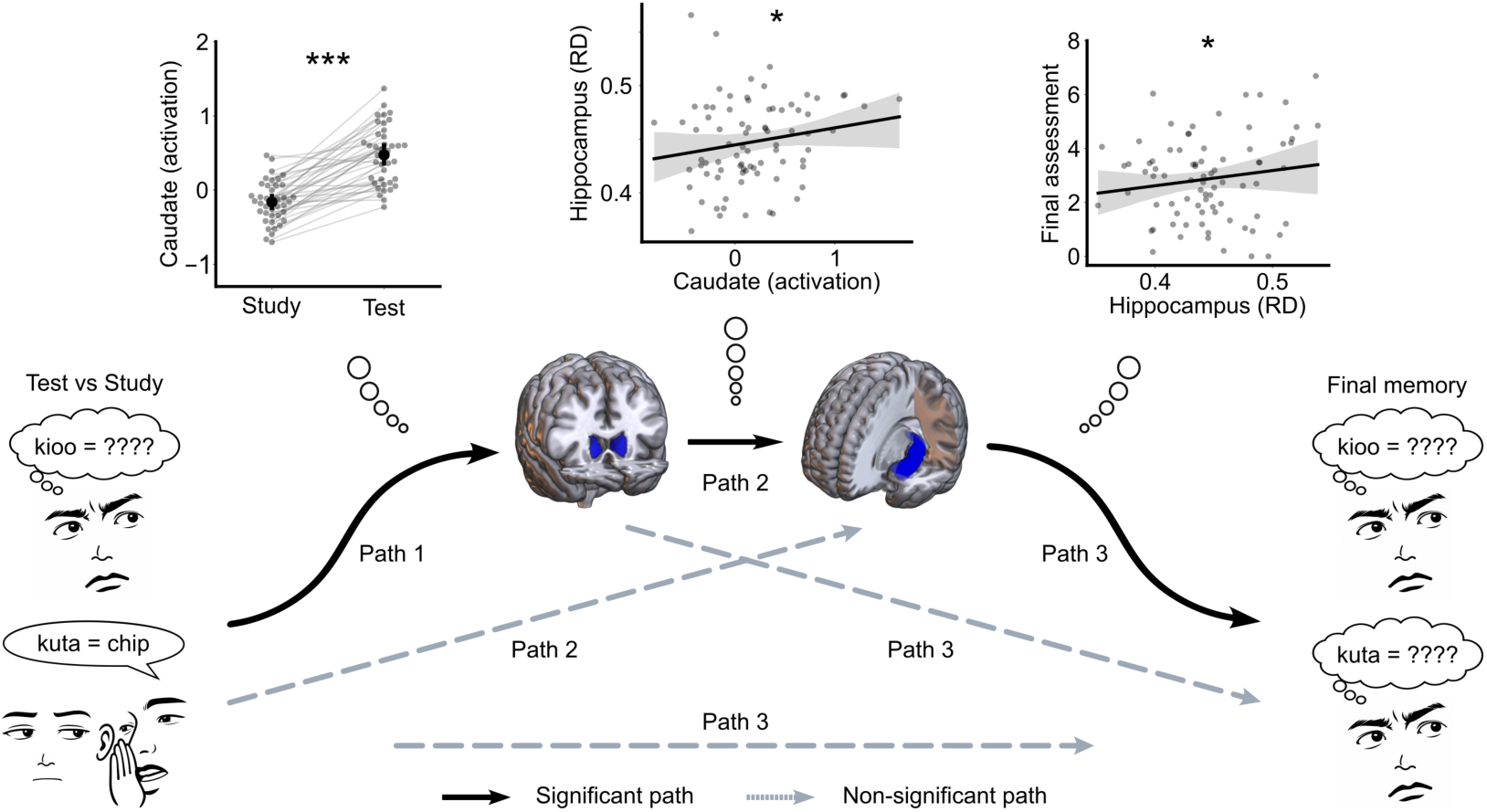
Caudate-hippocampal representational expansion fully mediates the testing effect. **Path 1,** Test, rather than study, elicited caudate activation. **Path 2,** Caudate activation fully mediated the testing effect on hippocampal representational expansion. **Path 3,** Hippocampal representational expansion fully mediated the testing effect on final memory.

The direct testing effect on final memory was significant when no mediators were included (*χ*^2^(1, N = 40) = 4.344, *p* = .039, *β* ± *95% CI* = .109 ± .104). However, the testing effect was no longer significant after caudate activation and hippocampal representational dissimilarity were included as mediators (*χ*^2^(1, N = 40) = 2.747, *p* = .104, *β* ± *95% CI* = .151 ± .183). Within the mediation pathway, learning modality (testing / studying) positively predicted caudate activation (*χ*^2^(1, N = 40) = 56.988, *p* < .001, *β* ± *95% CI* = .501 ± .131). When learning modality and caudate activation simultaneously predicted hippocampal representational dissimilarity, only caudate activation was a significant predictor (caudate: *χ*^2^(1, N = 40) = 4.177, *p* = .046, *β* ± *95% CI* = .178 ± .175; learning modality: *χ*^2^(1, N = 40) = 1.154, *p* = .288, *β* ± *95% CI* = .077 ± .144). When learning modality, caudate activation, and hippocampal representational dissimilarity were simultaneously entered as predictors of final memory, only hippocampal representational dissimilarity was a significant predictor (hippocampus: *χ*^2^(1, N = 40) = 4.491, *p* = .038, *β* ± *95% CI* = .264 ± .248; caudate: *χ*^2^(1, N = 40) = .027, *p* = .871, *β* ± *95% CI* = -.018 ± .225; learning modality: *χ*^2^(1, N = 40) = 2.747, *p* = .104, *β* ± *95% CI* = .151 ± .183). Therefore, the feedback-free testing effect was fully mediated by the caudate-hippocampal pathway.

We also examined mediation models incorporating other striatal subregions (i.e., putamen), the midbrain, and representational dissimilarity in the parahippocampal or inferior temporal cortex (Extended Data Fig. 8). Some mediation pathways from putamen (or midbrain activation) to hippocampal (or parahippocampal) representational dissimilarity were also significant. However, among all models tested, only the mediation pathway through caudate activation and hippocampal representational dissimilarity could fully mediate the testing effect on final assessment memory. None of the mediation models incorporating inferior temporal representational dissimilarity yielded a significant mediation effect. These findings support a unique role for dopaminergic-hippocampal circuitry in the feedback-free testing effect.

## Discussion

We developed a temporal prediction error account for the testing effect. Our TPE models reproduce and provide mechanistic explanations for several key findings about the testing effect. Our models generated TPE-specific behavioural and neural predictions. Consistent with the behavioural prediction, the human testing effect peaked at intermediate levels of initial studying, where temporal prediction errors should be the largest. Our fMRI experiment supported the neural prediction by identifying a pathway from caudate activation to hippocampal representational expansion as a neural mediator of the testing effect.

We have previously established an initial link between external prediction errors and the feedback-based testing effect^2,19^. The current temporal prediction error framework extends this to feedback-free testing and offers a potentially unifying framework that accommodates the diverse and bewildering empirical features and existing theories of the testing effect. First, both feedback-based and feedback-free testing effects can be incorporated into a single temporal prediction error framework. Feedback-based testing can be viewed as a special case in which the external target signal functions as the final prediction, thereby ensuring both successful retrieval and temporal prediction error generation. Second, the retrieval effort theory proposes that it is the retrieval effort during the testing, rather than studying condition, that elicits the testing effect, which can be interpreted as temporal prediction errors^43–45^. Indeed, people are more likely to experience a transition from an unclear initial prediction to a clear final prediction during effortful retrieval (e.g., what must be broken before you use it?), compared to effortless retrieval (e.g., which city is the capital of France?). Moreover, retrieval effort theory does not explain the feedback-based testing effect^9–11^, a limitation addressed by our prediction error framework. Third, the temporal prediction error framework explains why the testing effect increases with retention interval^1,5,33^ and how this interacts with initial studying level, providing a mechanistic interpretation of the bifurcation distribution theory^34,35^. Finally, the testing effect has also been examined from a semantic-network perspective^46,47^. Our framework extends this perspective by suggesting that dopamine-elicited hippocampal representational expansion may promote more differentiated semantic networks, thereby reducing interference.

A growing body of evidence suggests that temporal prediction errors play a critical role in human learning^17,25,31^. For example, correct responses elicit the same dopaminergic circuitry (e.g., ventral striatum and midbrain) as external reward and prediction errors^23,24,27^. Moreover, fluctuations in human confidence can be seen as a form of temporal prediction error, which engages the ventral striatum and enhances visual perceptual (e.g., motion discrimination) and language learning^23–25,27^. Interestingly, a recent study using Mooney images (i.e., two-tone black-and-white images derived from photographs) found that moments of insight were associated with representational changes in the visual cortex and increased hippocampal activity, which enhanced subsequent memory^31^. These findings resonate with our finding that the neural pathway from caudate activity to hippocampal representational expansion contributes to declarative memory.

Computationally, learning from temporal prediction errors is related to both temporal-difference (TD) learning^15^ and contrastive divergence learning^4,48^. In reinforcement learning, TD models use discrepancies between successive reward predictions to update value estimates without waiting for the final reward^15^. TD models and their generalizations have proven extremely successful in solving reinforcement learning problems due to their ability to efficiently deal with sparse rewards^49^. Similarly, contrastive divergence learning updates network weights by contrasting network activities across different training stages^50,51^. However, TD learning relies on information (i.e., new states) from the external environment to update predictions^30^. Likewise, contrastive divergence learning compares internally generated network activity statistics with those driven by external training data^48^. Our TPE model generalizes this notion as it can also learn from temporal prediction errors arising solely from evolving internal representations. This is consistent with many real-world learning situations where insights emerge through thinking^31^. Moreover, our TPE model relies solely on local error signals for training, potentially offering an avenue toward a biologically plausible alternative to backpropagation^14,52^.

Learning from temporal prediction errors aligns with recent advances in self-supervised learning^53^. Self-supervised learning develops high-level representations useful for downstream tasks by encouraging consistent representations across different views of the same input data or predicting masked data from its visible context^54,55^. For example, next-token prediction in autoregressive large language models can be viewed as a form of self-supervised learning, in which models learn to predict subsequent tokens from the preceding context^56^. Although these approaches do not require manually annotated labels, their learning targets are still derived from external input data. Recent self-supervised approaches, such as Joint-Embedding Predictive Architectures (JEPA)^57^, suggest that predicting latent representations of masked inputs can help capture high-level structure that is less wasteful and more useful for downstream tasks. These architectures can use an internally computed learning signal that prevents representational collapse^53^ and has been shown to allow convergence of different modalities to the same representation^21^. Consistently, our TPE model suggests that learning from self-generated representations, rather than from externally provided correct answers, can promote the representational expansion of hidden space to reduce interference. However, how temporal prediction errors arise in more complex computational and biological systems remains to be investigated. Many studies suggest that the representational contrast between different neural systems may generate temporal prediction errors^3,4,58^. For example, the hippocampus and neocortex hold distinct neural representations^59–63^. The hippocampus rapidly encodes detailed episodic representations, whereas the neocortex gradually integrates novel experiences into compressed and abstract representations^60,61^. During testing, a partial cue may first activate an incomplete or ambiguous neocortical representation. The hippocampus may then recover a more complete representation through pattern completion^63–65^. The discrepancy between the initial neocortical representation and the recovered hippocampal representation may generate temporal prediction errors that guide the updating of neocortical representations^3^. However, this contrastive-learning based collaboration between the hippocampus and neocortex requires future investigation.

From an educational perspective, temporal prediction errors may provide a general theoretical framework for understanding various effective learning strategies beyond the testing effect. For example, the interleaving effect entails that studying materials in an interleaved pattern (e.g., *mdudu*, *atay*, *mdudu*, *atay*) is more effective than a blocked schedule (e.g., *mdudu*, *mdudu*, *atay*, *atay*)^43,66,67^. From the perspective of temporal prediction errors, interleaved learning introduces spacing between repetitions, allowing partial forgetting and thereby creating conditions that generate temporal prediction errors. As discussed (and modeled) above, longer intervals between initial learning and subsequent testing (or restudy) enhance the testing effect^43,44^. Moreover, curriculum learning suggests that progressing from easy to more difficult tasks optimizes learning efficiency, a principle observed in both artificial neural networks and human learners^68–70^. Progressing from easy to difficult tasks may help ensure that each task remains at an intermediate level of difficulty relative to the learner’s current ability, which sustains high levels of temporal prediction errors. Finally, many other learning strategies are also inherently predictive or generative, including, but not limited to, concept mapping^71^, self-explanation^72^, and learning by teaching^73^. Our framework promises an avenue to study these strategies via a combined computational-empirical approach.

## Methods

### TPE model

The TPE model comprises an L2 input layer, an L1 teacher-feedback layer, and an L1 output layer (Fig. 1a-b). Both input and teacher layers use one-hot encoding, with each input neuron representing an L2 word, and each output neuron representing an L1 word. Moreover, we distinguish two timescales, with *n* indexing different trials, and *t* indexing steps of evidence accumulation and output neuron activation within a trial. L2-L1 weights (**W**) remain fixed within each trial and are updated at the end of each trial.

Within a trial, output neurons accumulate evidence based on a drift-diffusion process:

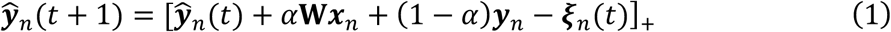

Here, ***x****_n_* denotes the L2 input vector on trial *n*, and ***y****_n_* denotes the teacher feedback vector (if present; otherwise, **y***_n_* = **0**). Both ***x****_n_* and ***y****_n_* remain fixed within a trial. The vector ***ŷ****_n_*(*t*) represents the accumulated evidence, or activation, of the L1 output neurons at time step *t*. The parameter *α* controls the relative contributions of the L2 input and teacher feedback. During testing, *α* is set to 1, so L1 neuronal activation is driven by the L2 input alone. During studying, *α* is set to 0.5, so both the L2 input and the teacher-feedback contribute to the L1 neuronal activation. The noise term ***ξ*** is sampled from a uniform distribution with an interval from 0 to

*δ*, which suppresses the activation of output neurons:

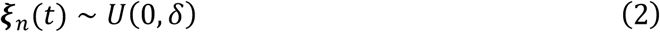

At the end of each learning trial, L2 -L1 weights are updated according to:

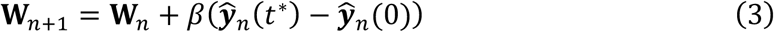

Here, ***ŷ****_n_*(0) and ***ŷ****_n_*(*t*^∗^) are the initial and final (at time step *t*\*) activations of the output neurons, respectively. The learning rate *β* was set to 0.1 during initial studying (Phase 1) to avoid ceiling performance, and to 1 during the testing or studying (Phase 2) to enable one-shot learning. Simulation results are robust across parameter settings that avoid ceiling and floor effects.

During the final memory test (Phase 3), weights are frozen, and output activation follows the same within-trial dynamics with *α* set to 1. Performance is quantified as the final activation of the correct output neuron. Connection weights are not updated during this phase. The retention interval between Phase 2 and Phase 3 is manipulated by decaying the L2-L1 weights formed during Phase 2:

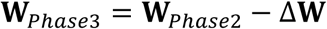

Here, **ΔW** denotes the extent of forgetting and serves as a proxy for the retention interval.

### NTPE model

In the NTPE model, we add a hippocampal hidden layer to examine whether TPE-elicited representational expansion can account for the testing effect (Extended Data Fig. 4a-b). Importantly, temporal prediction errors in the NTPE model are computed as the difference between hippocampal representations across two phases of a training trial, analogous to contrastive divergence learning.

#### Data

There are *N* L2-L1 word pairs. Each L2 word *n* is represented by a vector ***x****_n_* ∈ ℝ*^N^*^+*G*^, comprising a word-specific component and a shared group component:

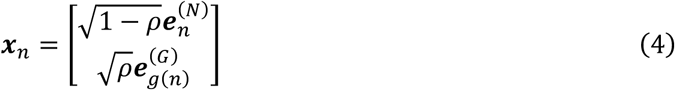

Here, 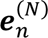 is an *N*-dimensional one-hot vector specific to word *n*, and 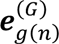 is a *G*-dimensional one-hot vector representing its group. L2-L1 word pairs are evenly distributed across *G* groups. The parameter *ρ* controls the degree of overlap among L2 words. Moreover, each L1 word *n* is represented by a one-hot vector ***y****_n_*.

#### The plus phase

The input-hippocampus connections are represented by matrix **A**, and the hippocampus-output connections by matrix **B**. In each training trial, the NTPE model has two phases of activity: the plus (forward) phase and the minus (backward) phase. In the forward phase (left panels in Extended Data Fig. 4a-b), the L2 input elicits a hippocampal representation, which in turn drives L1 output. The input layer propagates the signal to the hippocampus:

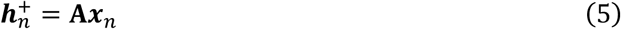

A *k-winner-take-all* operation retains the activations of the *k* most active hippocampal neurons and sets all other remaining activations to zero, yielding 10% representational sparsity (and we set *k* = 8). The resulting hippocampal activation is then normalized to unit Euclidean norm and recorded as the plus-phase representation for the following TPE learning. This plus-phase hippocampal representation, in turn, elicits activations in the output layer:

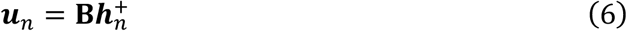

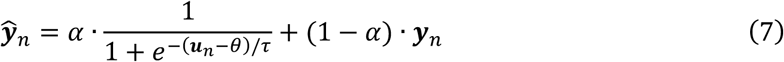

Here, θ and τ denote the threshold and temperature of the sigmoid function, respectively. The parameter α controls the relative contribution of hippocampal representations and teacher feedback ***y****_n_* to the output activation, which is set to 1 during testing and 0 during studying. During testing, the shared input and hippocampal neurons of L1 words may activate both the target L1 neuron and similar but incorrect distractors (left panel in Extended Data Fig. 4a). In contrast, teacher feedback during studying only activates the target L1 neuron (left panel in Extended Data Fig. 4b).

#### The minus phase and TPE learning

In the minus phase (middle panel in Extended Data Fig. 4a-b), the output representation reactivates the hippocampal representation as a minus-phase representation:

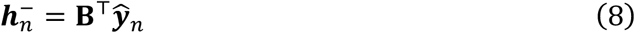

The TPE is computed as the hippocampal representational difference between the plus phase and the minus phase:

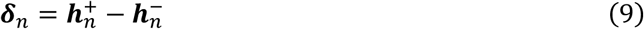

The key distinction is that 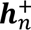 is driven solely by the target L2 input, whereas 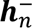 reflects both target L1 output and similar L1 distractors. In other words, 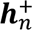 contains more hippocampal neurons specific to the target word, but 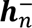 contains more hippocampal neurons associated with distractors. Learning from the TPE signal can therefore selectively strengthen or retain connections between the target L2 input and its specific hippocampal neurons:

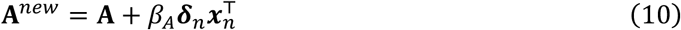

Moreover, because the teacher feedback suppresses the generation of distractor L1 outputs, the TPE during studying is weaker than that during testing. Finally, **B** is updated by enhancing connections between the strongest output neuron (i.e., one-hot encoded as ***c****_n_*) and the new hippocampal representation:

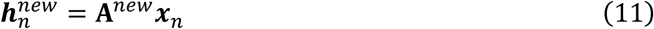

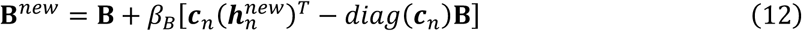

### Behavioural experiments

We recruited 144 participants from the online recruitment platform of the local institution. Each participant received one course credit for participation (mean age = 18.86, SD = 1.86, range = 17-35; 126 female participants, 17 male participants, one participant did not report gender). This study was conducted under the ethical guidelines outlined in the General Ethics Protocol of the local institution, with all participants providing informed consent. All participants completed the experiment online. The experiment was programmed using jsPsych^74^.

Participants were instructed to learn 40 Swahili-Dutch word pairs, with pairings randomized for each participant. Following the experiment, participants were debriefed that the Dutch words were not genuine translations of the Swahili words. The experiment consisted of three phases: Initial studying, Test vs Study, and Final memory test. To avoid presenting the same word pairs in close temporal proximity across phases, word pairs were randomly assigned to two blocks for each participant and presented in a fixed block order within each phase.

#### Phase 1: Initial studying

Participants completed initial studying on 40 Swahili-Dutch word pairs, presented in a random order, with each word pair displayed for 4 seconds (Fig. 2a). We assigned each participant to one of two groups, with one group completing two learning rounds (71 participants), and the other completing five (73 participants). In each round, two attention checks were presented at random time points. During each attention check, a random Dutch letter was boxed, and participants were required to select the corresponding letter from nine options using a mouse press.

#### Phase 2: Test vs Study

In Phase 2, participants either completed a test or studied the word pairs again, with word pairs randomly assigned to the test or study conditions for each participant (Fig. 2b). In the test condition, participants were presented with a Swahili word and attempted to recall the corresponding Dutch translation. They were instructed to press the space bar once they had successfully retrieved the Dutch translation, and to withhold a response if they were unable to recall it. The Swahili word remained on the screen for 8 seconds regardless of response. Reaction time was defined as the interval between the Swahili word onset and keypress. After pressing the space bar, participants had to report a randomly probed letter from the Dutch translation by selecting from nine options using a mouse. With this procedure, we ensured that participants retrieve their answer while we could measure response time precisely^75^. Finally, they rated their confidence in their retrieved answer on a scale ranging from “very uncertain” to “very certain” using a slider. The procedure in the study condition was nearly identical to that in the testing condition, except that the correct Dutch translation was presented.

#### Phase 3: Final memory test

Participants completed a final memory test 24 hours after Phase 2 (Fig. 2c). The procedure was largely identical to the testing condition in Phase 2. The only difference was that participants immediately proceeded to the next step after pressing the space bar.

### Behavioural data analysis

Behavioural data were analyzed using generalized linear mixed models (GLMMs) in R ^76^. All independent variables were mean-centered. Random intercepts were included in all models. For trials in which participants did not press the space bar during the test, accuracy was coded as 0 and reaction time as 8 seconds (the maximum response window).

### fMRI experiment

Before the formal experiment, participants completed an online screening questionnaire to confirm that they reported no smoking, alcohol consumption, or medication use within 24 hours before scanning and no history of psychiatric disorders. They also completed an online practice session to familiarize themselves with the experimental procedure, as providing detailed instructions in the scanner was difficult. This practice session followed the same procedure as the fMRI experiment but omitted Phase 3 and used different word pairs. Following screening, 41 native Dutch speakers were enrolled in the formal fMRI experiment. Participants received €40 for their participation. One participant did not complete the experiment due to physical discomfort, resulting in a final sample of 40 right-handed participants (mean age = 24.93 years, SD = 5.23, range = 18–37; 24 females, 16 males). The study was approved by the local ethics committee, and all participants provided informed consent.

The fMRI experiment comprised four phases: Initial studying (Phase 1), Test vs Study (Phase 2), Representational measurement (Phase 3), and Final memory test (Phase 4). Phases 1-3 were programmed in PsychoPy^77^, and Phase 4 was programmed in jsPsych^74^. Only Phases 2 and 3 were conducted in the scanner. In Phase 1, all participants completed five rounds of initial studying, following the same procedure as in the behavioural experiment (Fig. 3a).

In Phase 2, participants completed the same test and study procedures as in the behavioural experiments, with the primary difference being the response modality (Fig. 3b). Participants responded using two response pads (one in each hand), each with two buttons. They pressed any button once they successfully retrieved the Dutch translation during the test stage. Subsequently, they used the left-hand buttons to move a cursor (red box) and the right-hand (left) button to select the corresponding Dutch letter during the choice stage. The same response mapping was used to adjust the confidence rating slider. Two jittered fixation intervals following a Poisson distribution were inserted before the test and choice stages (mean = 4.00 seconds, SD = 1.10).

In Phase 3, a random subset (20/40) of Swahili words was repeatedly presented across four scanning runs, with each Swahili word randomly appearing twice per run (1.5 seconds per Swahili word), to estimate word-specific neural representations. Jittered fixation intervals following a Poisson distribution were presented between trials (mean = 4.07 seconds, SD = 1.16). In addition, six English words were randomly interspersed in each run as attention checks. Participants were instructed to press any button when an English word appeared. In Phase 4, participants completed a final memory test 24 hours after Phase 3 (online), following the same procedure as in the behavioural experiment.

### fMRI data acquisition

MRI data were acquired at the Ghent Institute for Functional and Metabolic Imaging Core Facility (CORE GIfMI) at Ghent University (Belgium) using a 3T Siemens PrismaFit (Siemens Healthineers, Erlangen) MRI scanner, with a 64-channel head coil. A 3D high-resolution anatomical image was obtained using a T1-weighted MPRAGE sequence [flip angle (FA) = 9°; matrix size = 176 × 256 × 256; interpolated voxel size = 1.0 × 1.0 × 1.0 mm]. In addition, we acquired a field map per participant, to correct for magnetic field inhomogeneities (TR= 679ms; TE = 7.38ms; FA= 60°). Whole-brain functional images were acquired using a T2*-weighted EPI sequence (TR = 1500ms; TE = 30ms; FA= 65°; matrix size = 104 × 104 × 72; voxel size = 2 × 2 × 2mm).

### fMRI data analysis

#### Preprocessing

MRI data were preprocessed using fMRIPrep (v23.1.0), including motion correction, fieldmap-based geometric distortion correction, slice-timing correction, co-registration of functional and anatomical images, and normalization to Montreal Neurological Institute (MNI) space. Event-related regressors were convolved with a canonical hemodynamic response function (HRF) within a general linear model (GLM) to model the Blood-Oxygen-Level-Dependent (BOLD) signal. For univariate activation analysis, functional images were spatially smoothed using a 5 mm full width at half-maximum (FWHM) Gaussian kernel, whereas no spatial smoothing was applied for representational similarity analysis.

#### Univariate activation analysis

Univariate activation analyses were conducted using SPM12. At the individual level, a GLM (Phase 2) modeled question onsets (separate regressors for test and study conditions) as boxcar regressors. Choice onsets, confidence onsets, and fixation onsets were all modeled as delta regressors. Condition-specific activations were identified by contrasting the beta maps in test and study conditions (test = 1, study = -1). The resulting contrast maps were collected for the group-level analysis, with significance assessed using a false discovery rate (FDR) correction (*P* < 0.01).

#### Representational similarity analysis

Representational similarity analysis (RSA) was conducted using the Nilearn package (v0.13.1) in Python (v3.10). At the individual level, a GLM was built to model each Swahili word onset and fixation onsets as delta regressors in Phase 3 (separate GLMs were estimated for each run in Phase 3). The resulting z-statistic maps for each Swahili word were extracted. Within each participant, pairwise cosine dissimilarity (1 *–* cos(*z_i_, z_j_*)) was computed between the z-maps of all Swahili word pairs (*i*, *j*) within a predefined region of interest (e.g., hippocampus), yielding a word-by-word dissimilarity matrix (Fig. 4a-d). These matrices were then partitioned according to whether the word pairs had been assigned to the test or study condition in Phase 2. Mean dissimilarity values were computed separately for the tested and studied words and compared at the group level. The above analysis was repeated across all regions defined in the Harvard-Oxford atlas. Statistical significance was assessed using a Bonferroni correction (across a family of 113 regions in the Harvard-Oxford atlas). When using representational dissimilarity to predict final memory, we included Test versus Study as a covariate to control for potential confounding effects.

## Data availability

The behavioural data that support the findings of this study are available in Zenodo with the identifier(s) [10.5281/zenodo.24718928]. The MRI data that support the findings of this study are available from the corresponding author upon reasonable request.

## Code availability

All scripts that support the findings of this study are available in Zenodo with the identifier(s) [10.5281/zenodo.24718928].

## Acknowledgements

The authors gratefully acknowledge Pim Pullens, Pieter Vandemaele, Stephanie Bogaert of the GIfMI Core Facility at Ghent University (Belgium) for the use and support on the 3T Siemens PrismaFit (Siemens Healthineers, Erlangen) MRI scanner. We also appreciate Daxun Zhu for assistance with fMRI data collection, Stefania Mattioni and Chiara Gambi for comments and discussion.

## Author Contributions

H.C. designed the research, collected the data, performed data analysis, and wrote the manuscript. J.R. designed the research and collected the data. C.B.C. and T.V. designed the research and wrote the manuscript. All authors discussed the results and commented on the manuscript.

## Materials & Correspondence

Correspondence and material requests should be addressed to Haopeng Chen.

## Extended Data

**Extended Data Fig. 1:**
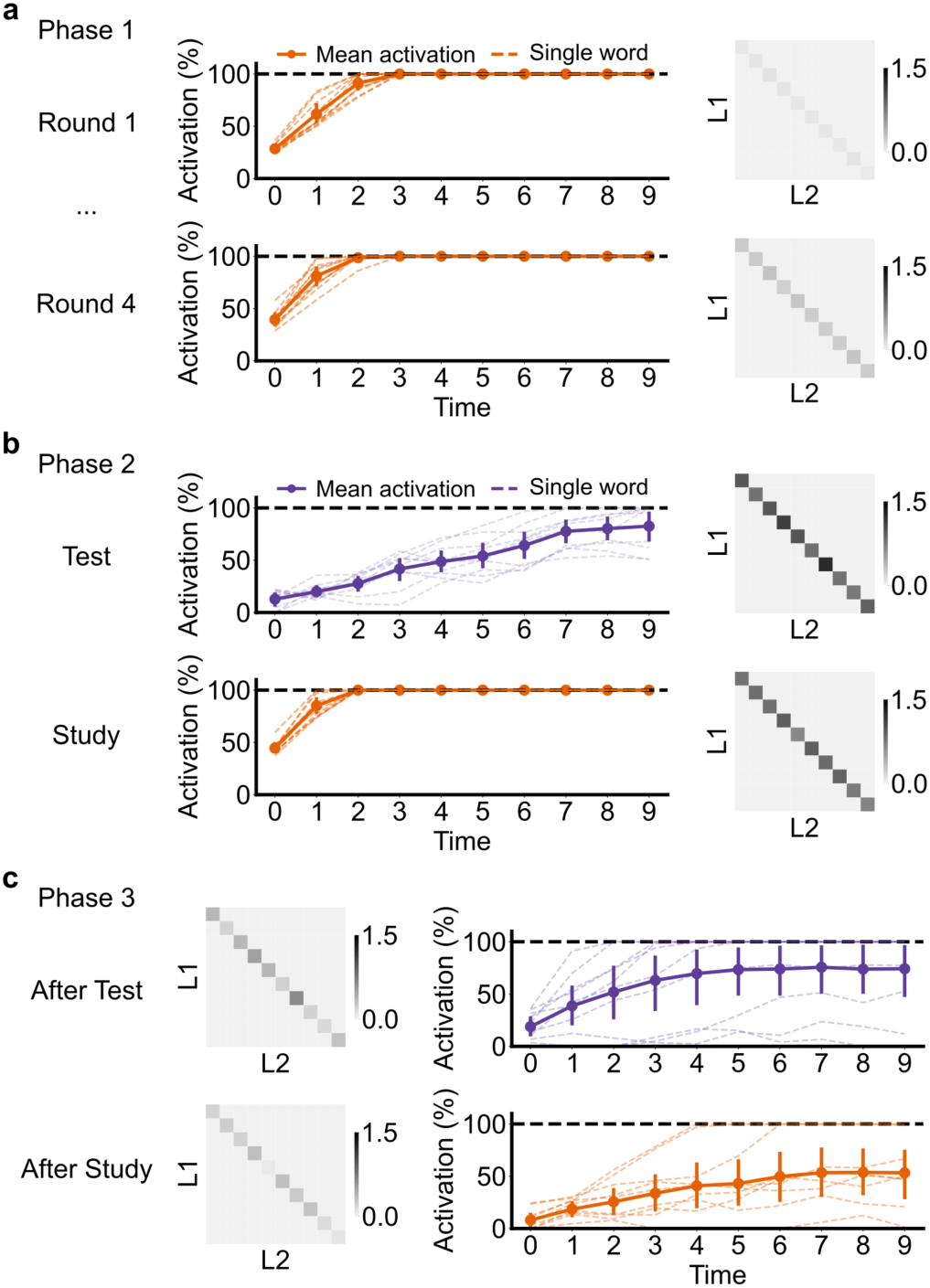
How does the TPE model reproduce the testing effect. **a,** Left panels show the activation of the correct output unit during the first and the last initial studying rounds, whereas right panels show the L2-L1 connections after each initial studying round (the diagonal line indicates correct L2-L1 connections). As learning progresses, L2-L1 connections increase, while temporal prediction error correspondingly decreases. **b,** Activation of the correct output neuron and the L2-L1 connections after Test or Study. **c,** Left panels depict the L2-L1 connections prior to the final assessment, whereas right panels depict the activation of the correct output unit during the final assessment.

**Extended Data Fig. 2:**
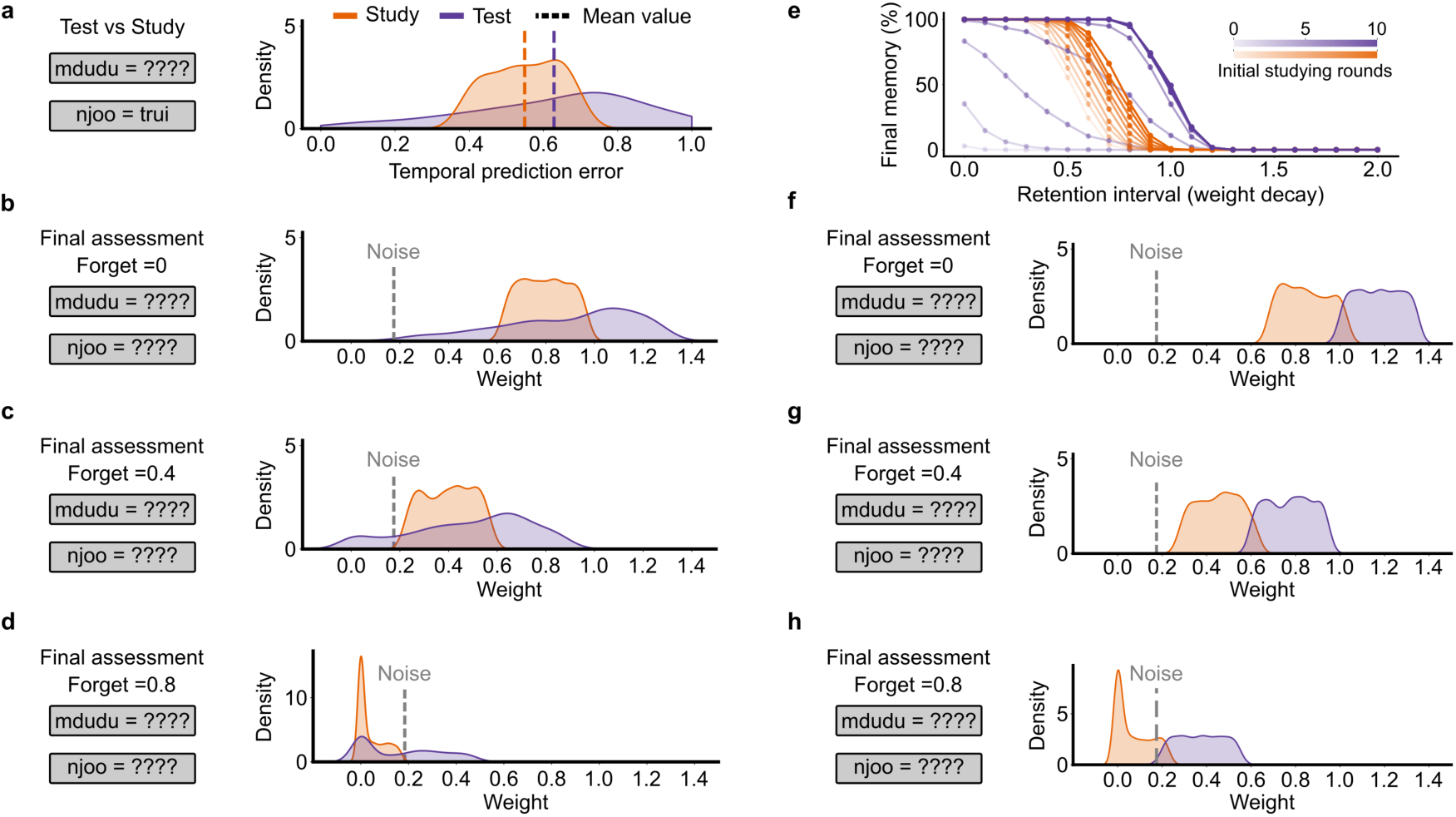
How does the TPE model reproduce the increasing testing effect with retention interval. **a,** The distribution of temporal prediction errors in the testing condition is broader than that in the studying condition. **b-d,** Distributions of correct L2-L1 connections (weights) across all trials of the final assessment. **b,** With no forgetting, nearly all correct weights exceed the stochastic noise in both testing and studying conditions, resulting in comparable final assessment performance after test and study. **c,** At a moderate forgetting rate (0.4), weak correct weights in the testing condition are suppressed by noise, whereas most correct weights in the studying condition still survive, producing a studying advantage. **d,** At a high forgetting rate (0.8), only strong correct weights formed by large temporal prediction errors in the testing condition still survive, producing a testing advantage. **e,** The strength of initial studying modulates the interaction between learning modality and retention interval. **f-h,** When initial studying increases to a strong level (more than 6 rounds), the model consistently generates moderate-to-large temporal prediction errors during testing, eliminating the studying advantage at all forgetting rate levels.

**Extended Data Fig. 3:**
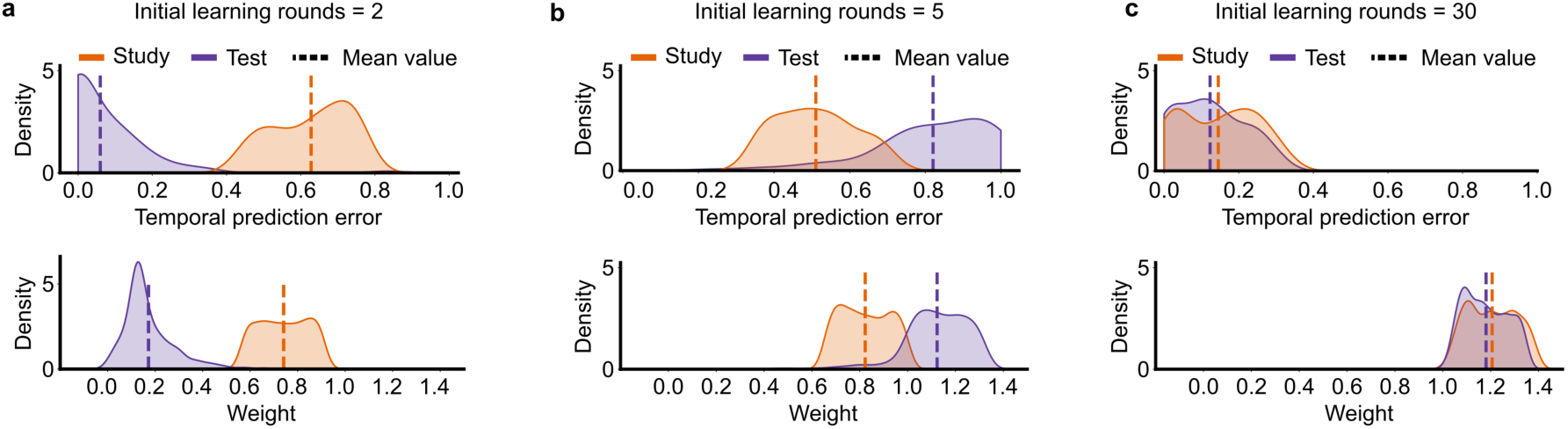
Why does the TPE model predict that intermediate knowledge promotes the largest testing effect. **a,** When initial study is weak, the model fails to retrieve the correct answer during testing but succeeds during studying, producing larger temporal prediction errors (upper panel) and stronger L2-L1 connections (weights; lower panel) during studying than during testing. **b,** At an intermediate initial studying level, the model successfully retrieves the correct answer in both testing and studying conditions, but temporal prediction errors and L2-L1 connections are larger during testing than studying. **c,** When initial learning is strong, the model retrieves the correct answer with minimal temporal prediction errors in both testing and studying conditions, yielding comparably strong L2-L1 connections.

**Extended Data Fig. 4.**
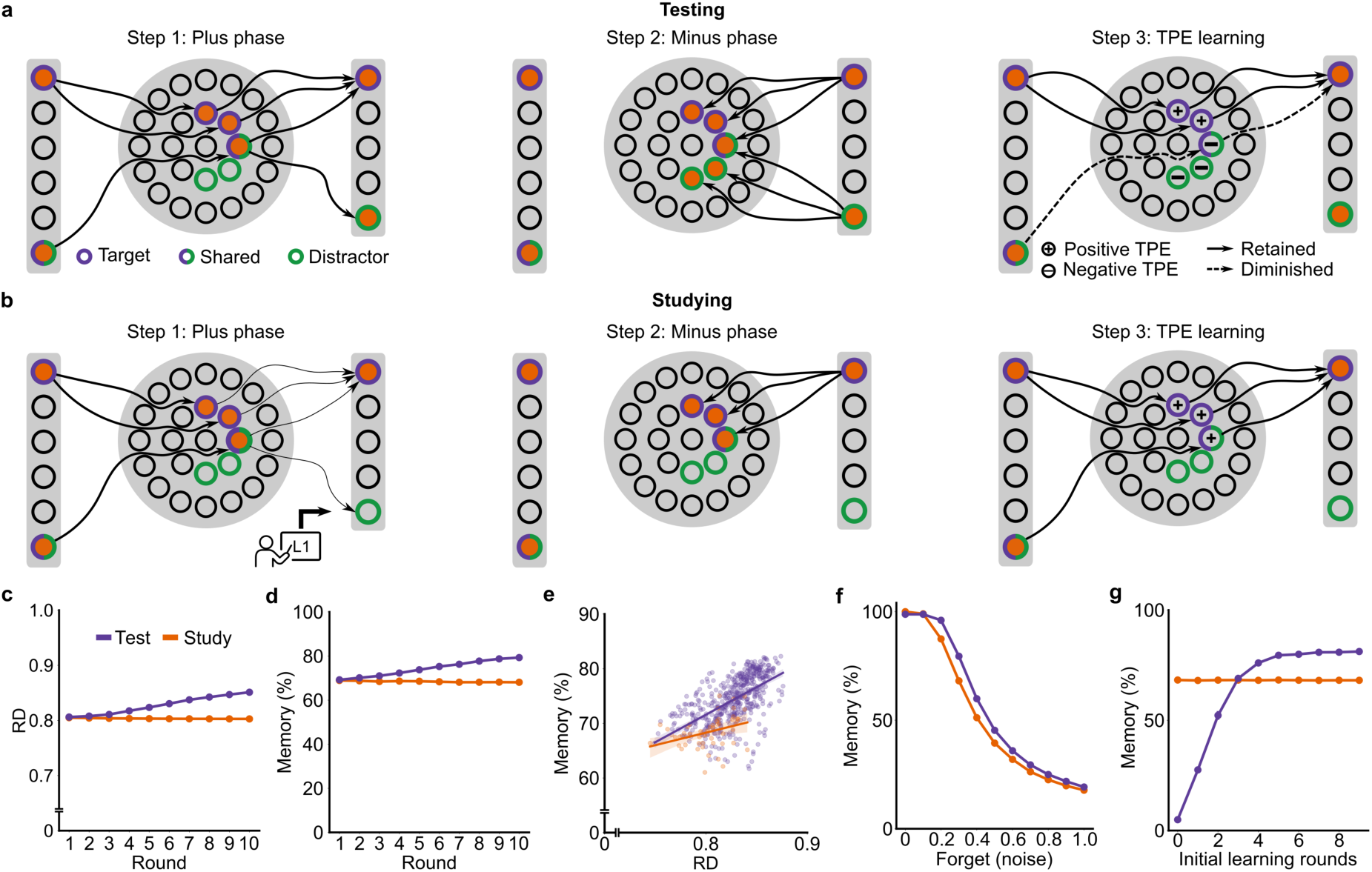
NTPE model predicts that the testing effect arises from TPE-induced hippocampal representational expansion. In the NTPE model, we add a hippocampal hidden layer and introduce interference among the L2 input words. **a,** Each L2 word is represented by one unique input neuron and one input neuron shared with several other L2 words. During the plus (forward) phase of testing (left panel), an L2 input activates both word-specific (target) hippocampal neurons and shared hippocampal neurons. This hippocampal representation is stored as a plus-phase signal for subsequent TPE learning. The shared hippocampal neurons can then activate both the target L1 output neuron and several distractors. During the minus (backward) phase (middle panel), the L1 output representation reactivates the hippocampus, yielding the minus-phase signal. The TPE is computed as the difference between the plus-phase and minus-phase hippocampal representations (right panel). Shared hippocampal neurons receive the signal from both the target and distractor L1 output neurons during the minus-phase, resulting in stronger activation than during the plus-phase (i.e., they only receive signals from the target L2 word during the plus-phase). Consequently, shared hippocampal neurons are usually associated with negative TPEs, whereas target hippocampal neurons exhibit positive or zero TPEs. TPE learning therefore selectively strengthens or preserves each word’s connections to target-specific hippocampal neurons while weakening connections to shared hippocampal neurons, promoting the separation (or expansion) of hippocampal representations. **b,** During studying, teacher feedback suppresses the activation of distractor L1 words, eliminating the TPEs that promote hippocampal representational expansion. **c,** The NTPE model undergoes five initial studying rounds, followed by 10 rounds of testing or studying. Testing, but not studying, enhances the dissimilarity of hippocampal representations (RD). **d,** Memory for L2-L1 word pairs is assessed after each testing or studying round using binary accuracy (correct or incorrect). Gaussian noise is added to the hippocampus to simulate forgetting. Testing, but not studying, leads to stronger long-term memory. **e,** Stronger hippocampal representational dissimilarity improves long-term memory. **f-g,** The NTPE model reproduces the increasing testing effect with forgetting and initial learning rounds. All results are from 50 simulations.

**Extended Data Fig. 5:**
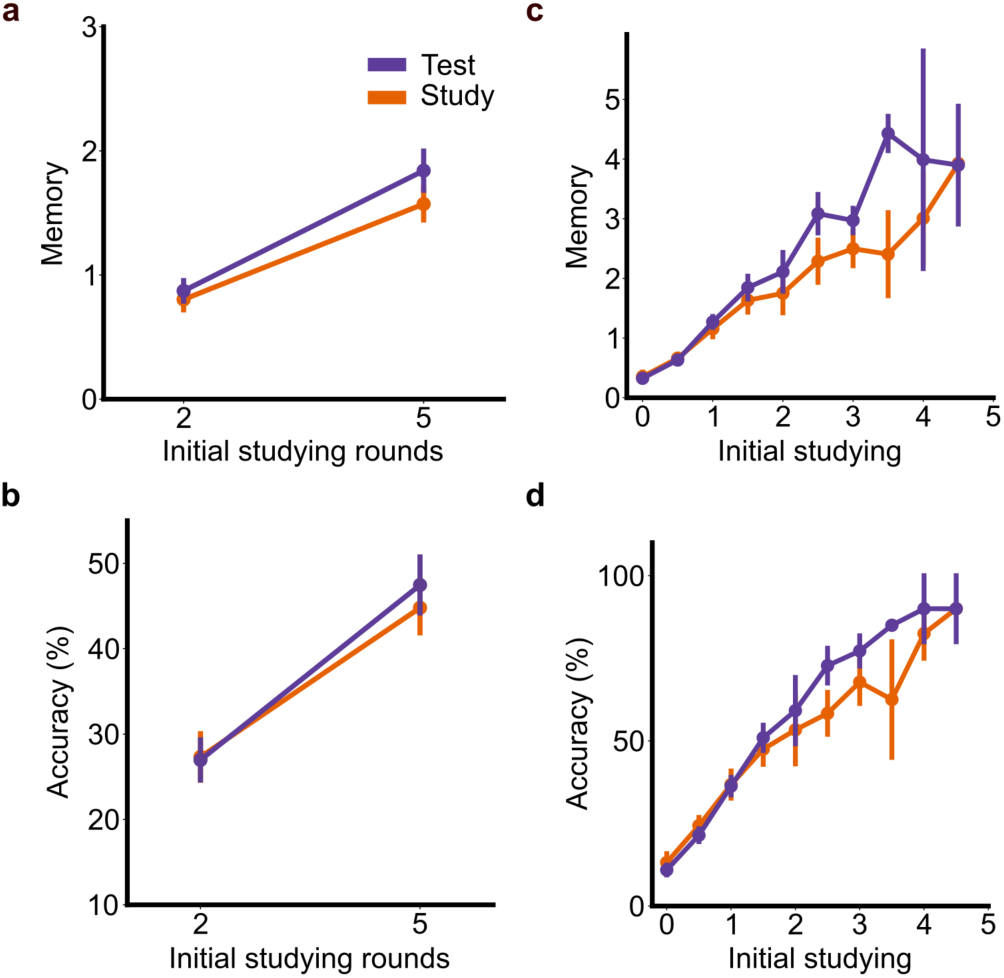
Testing effect and initial learning in behavioural experiments (with all participants included). The interaction effect between initial studying and the testing effect remained significant when all participants were included.

**Extended Data Fig. 6.**
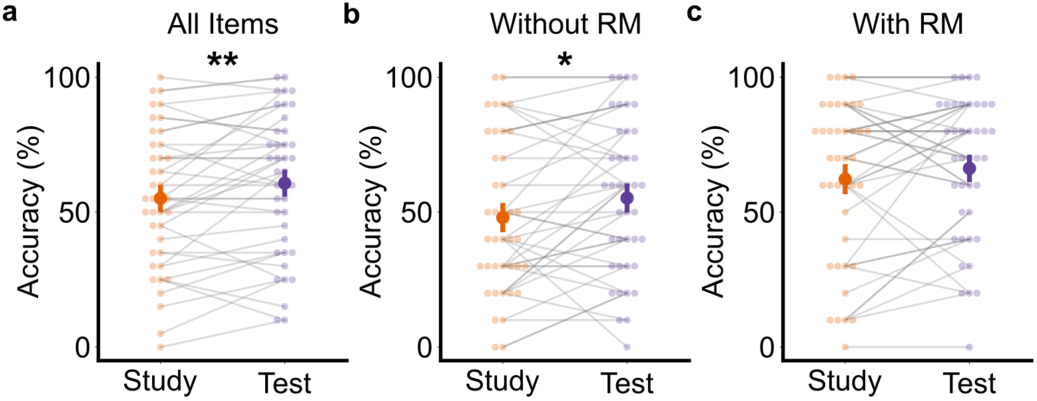
Testing effect on final test accuracy in the fMRI experiment. **a-c**, The testing effect was significant when all word pairs were included (panel a) and when only items without representational measurement were included (panel b), but not when only items with representational measurement were included (panel c). RM: Representational Measurement.

**Extended Data Fig. 7.**
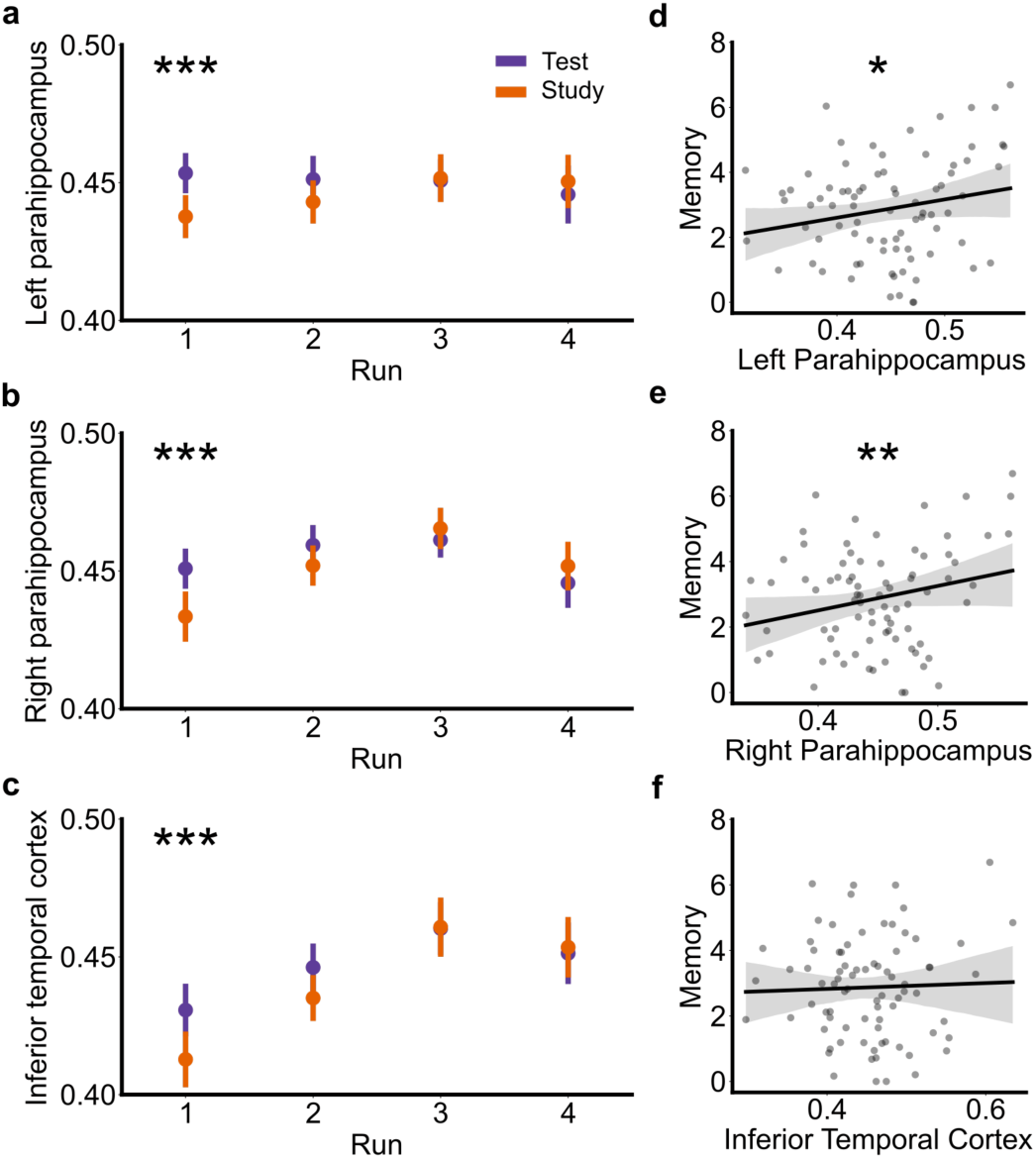
Testing effect on representational dissimilarity in the parahippocampal cortex and inferior temporal cortex. **a-c**, After testing, rather than studying, Swahili-word representations were more dissimilar in the parahippocampal cortex (panels a-b) and inferior temporal cortex (panel c). **d-f,** Representational dissimilarity in the parahippocampal cortex (panels d-e), but not in the inferior temporal cortex (panel f), positively predicted final memory.

**Extended Data Fig. 8.**
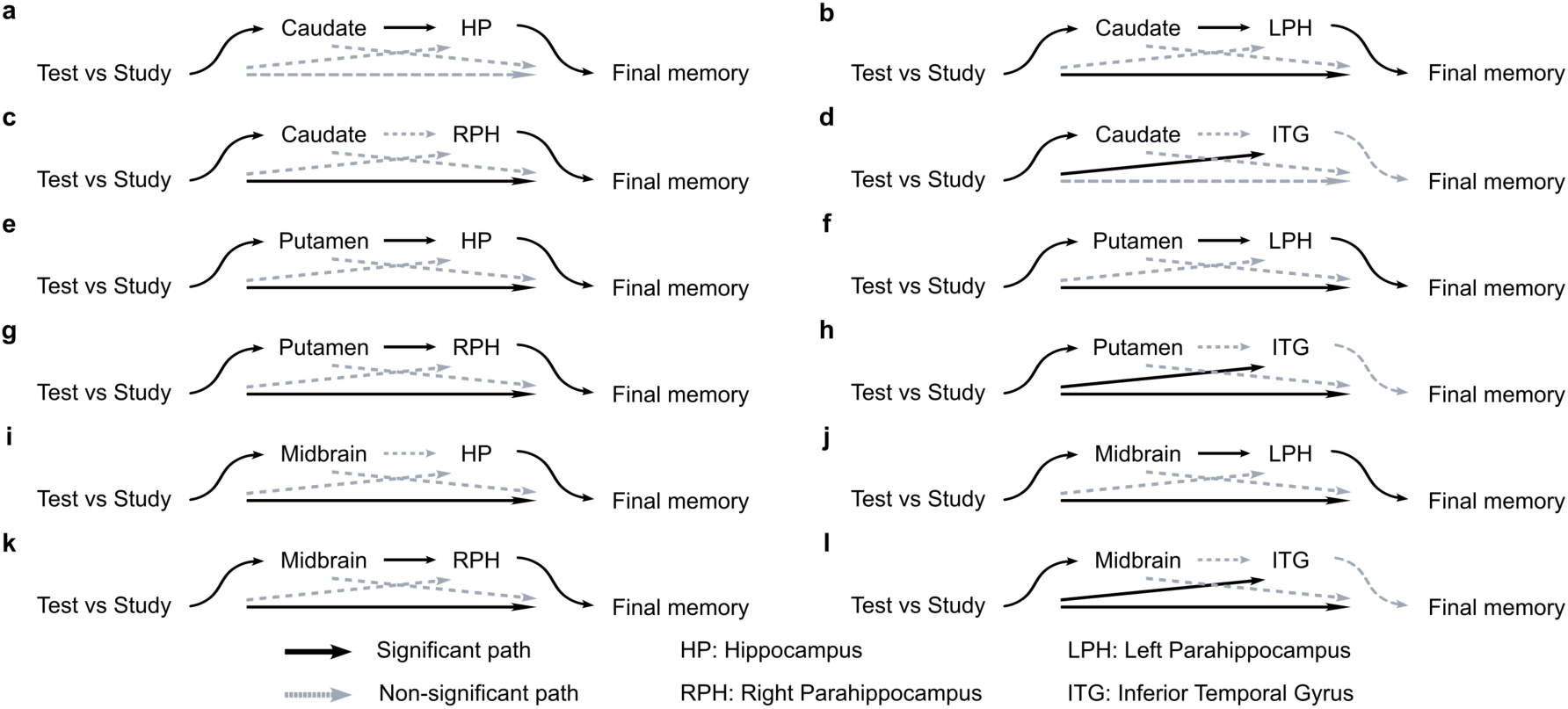
All mediation models of the feedback-free testing effect. **(1)** Among all models tested, only the caudate-hippocampal pathway fully mediated the feedback-free testing effect on final memory (Panel a). **(2)** The testing effect on hippocampal and parahippocampal representational dissimilarity was fully mediated by activation in canonical dopaminergic regions, including the caudate, putamen, and midbrain (Panels a, b, e, f, g, j, k). **(3)** Activation in canonical dopaminergic regions predicted representational dissimilarity in the hippocampus and parahippocampal cortex (Panels a, b, e, f, g, j, k), but not in the inferior temporal gyrus (Panels d, h, l). **(4)** Representational dissimilarity in the hippocampus and parahippocampal gyrus (Panels a-c, e-g, i-k), but not in the inferior temporal gyrus (Panels d, h, l), predicted final memory.

